# Anaerobic removal of GenX-type PFAS by methylotrophic methanogenic archaea

**DOI:** 10.64898/2026.12.23.776430

**Authors:** Esau De la Vega-Camarillo, Cesar Ivan Ovando-Ovando, Saurav Kumar Mathur, Jorge Arreola-Vargas, Sanjay Antony-Babu, Won Bo Shim, Michel Geovanni Santiago-Martínez

**Author notes:** Corresponding authors: Dr. Esau De la Vega-Camarillo, Dr. Michel Geovanni Santiago-Martínez.

## Abstract

Per- and polyfluoroalkyl substances (PFAS), often referred to as “forever chemicals”, are highly persistent environmental contaminants whose widespread use and distribution threaten the health of humans and ecosystems. GenX (HFPO-DA), a replacement for legacy PFAS, is an emerging environmental contaminant whose potential effects on anaerobic digestion raise concerns about its impact on microbial carbon cycling. However, its effects on methanogenic archaea (methanogens), key drivers of the global methane cycle, remain largely unexplored. Here, we investigated the response of the model methylotrophic methanogen *Methanosarcina acetivorans* to environmentally relevant concentrations of GenX and found that growth and methane and carbon dioxide production remained unaffected. Instead, GenX exposure induced the formation of an extracellular matrix and altered the expression of genes involved in methylotrophic methanogenesis, one-carbon metabolism, nitrogen metabolism, metal homeostasis, and an uncharacterized ArsR/SmtB-family regulator. We also observed increased extracellular fluoride concentrations and reduced recovery of parent GenX in live-cell cultures, suggesting partial PFAS biotransformation. These results indicate that *M. acetivorans* maintains methanogenesis and energy homeostasis during GenX exposure through substantial physiological remodeling. This work provides new insights into how persistent, fluorinated pollutants can influence the anaerobic stages of nutrient cycles, as well as the production of greenhouse gases and biofuels.

**Highlights:**

- *Methanosarcina acetivorans* maintained growth and methanogenesis during GenX exposure.
- GenX stimulated surface-associated biomass formation at environmentally relevant concentrations.
- *Methanosarcina acetivorans* removed GenX from liquid media.
- GenX exposure was associated with increased extracellular fluoride release.
- GenX alters the expression of genes involved in methanogenesis, nitrogen metabolism, and metal homeostasis.
- Methanogens may influence the environmental fate of emerging PFAS contaminants.

## 1. INTRODUCTION

Per- and polyfluoroalkyl substances (PFAS), commonly known as “forever chemicals”, are synthetic chemicals whose exceptionally strong carbon-fluorine bonds make them highly resistant to degradation. These properties have led to their widespread use in products ranging from non-stick cookware and stain-resistant fabrics to food packaging, firefighting foams, cosmetics, and industrial manufacturing processes [1]. As a result, PFAS contamination has become a global environmental challenge, posing significant risks to human health, animal populations, and the integrity of ecosystems.

Following the phaseout of legacy PFAS compounds such as perfluorooctanoic acid (PFOA), hexafluoropropylene oxide dimer acid (HFPO-DA), commonly known as GenX, was adopted as a replacement processing aid in fluoropolymer production [1]. However, the subsequent detection of GenX in surface waters and drinking water supplies surrounding manufacturing facilities has highlighted the environmental mobility and persistence of this emerging contaminant, raising concerns regarding its ecological and public health risks. For example, in the Cape Fear River watershed of North Carolina, GenX reached 631 ng L^−1^ in raw drinking water [2], and downstream of a fluorochemical plant in the Netherlands it reached 812 ng L^−1^ in river water and 11 ng L^−1^ in drinking water [3]. The widespread detection of GenX in multiple environments has raised concerns regarding its accumulation and transport within ecosystems [4,5], and the U.S. Environmental Protection Agency has issued a drinking water health advisory for it [6]. Therefore, the substitution of legacy PFAS with GenX has not fully mitigated environmental concerns and has highlighted the need to evaluate the toxicity and transformation of emerging PFAS.

Research on GenX transformation has focused primarily on physicochemical treatment technologies. Studies have compared the effectiveness of UV/sulfite reduction and UV/persulfate oxidation for GenX removal [7]. In contrast, biological transformation of highly fluorinated compounds remains poorly understood, and most microbial studies have focused on more reactive polyfluorinated substances [8]. Nevertheless, anaerobic systems have shown some potential for PFAS transformation. An organohalide-respiring microbial community was reported to cleave C-F bonds in two C6 per- and polyfluorinated compounds [9], while anaerobic microbial consortia were shown to defluorinate selected polyfluoroalkyl ether substances, with transformation strongly influenced by molecular structure [10]. Despite these advances, no biodegradation or biotransformation of GenX has been reported to date [11]. Furthermore, studies using aerobic and anaerobic wastewater microbial consortia observed no significant GenX transformation, with only minor reductions attributed to sorption processes rather than biodegradation [12]. Consequently, the effects of GenX on microorganisms that drive anaerobic digestion and anaerobic carbon cycling remain largely unknown.

Methanogenic archaea (methanogens) are key drivers of anaerobic carbon cycling, yet their interactions with PFAS remain poorly understood. *Methanosarcina acetivorans*, a metabolically versatile model methanogen, responds to redox and oxidative stress through metabolic reprogramming and the formation of stress-associated biofilms [13,15-17], making it an attractive model for investigating the effects of PFAS on methanogenesis and the physiology of anaerobic archaea. Evidence for PFAS impacts on methanogens is limited to mixed-community studies, in which PFAS inhibited acetoclastic methanogenesis [14]. However, studies involving mixed microbial communities cannot distinguish the direct effects of PFAS on methanogens from indirect effects mediated by other microorganisms. Furthermore, the effects of a persistent PFAS such as GenX on the growth, physiology, and stress responses of methanogens have not been investigated. In addition, microbial defluorination of GenX would release fluoride, a potent cellular toxin that microorganisms typically mitigate through dedicated fluoride export systems [18], raising the possibility that both GenX and PFAS-derived fluoride may influence the capability of this methanogen to grow and produce methane. Understanding these effects could provide important insights into how PFAS contamination influences anaerobic carbon cycling in natural environments and methane production during the anaerobic treatment of PFAS-contaminated wastewaters, with potential implications for biogas recovery.

Here, we investigated the response of the model methanogen *Methanosarcina acetivorans* to exposure to environmentally relevant concentrations of GenX. Contrary to our initial hypothesis that GenX would inhibit cell growth and methanogenesis, *M. acetivorans* showed a remarkable capacity to mitigate GenX stress through adsorption and sequestration mechanisms that reduced its bioavailability. Our findings provide new insights into the interactions between anaerobic archaea and PFAS and suggest previously unrecognized strategies by which methanogens could mitigate persistent, fluorinated pollutants, with broader implications for global carbon cycles, the production of greenhouse gases and biofuels and the metabolism of metals.

## 2. MATERIALS AND METHODS

### 2.1 Growth, gas production and GenX exposure

*Methanosarcina acetivorans* C2A (DSM 2834, ATCC 35395) was grown anaerobically in High-Salt (HS) medium [19], using anaerobic serum bottles. High-salt medium was prepared in an anaerobic chamber (COY Instruments, USA) as reported in [20], with the following adaptations that allow for the assessment of the effects of GenX on methylotrophic methanogenesis [21]. The anaerobic medium was supplemented with 100 mM methanol as the sole carbon source and buffered with 35 mM HEPES instead of sodium bicarbonate, with an initial pH of 6.8. Sodium sulfide (1.04 mM) and cysteine (8.2 mM) were used as reducing agents to establish anoxic conditions. Vitamin and trace mineral solutions were each added at 1% (v/v). Cultures were grown in 118 mL serum bottles containing 50 mL of medium, with an N_2_/H_2_ headspace (97.5:2.5, v/v) at atmospheric pressure. Cultures were incubated under strictly anaerobic conditions at 37 °C without shaking in the dark. Growth was monitored by measuring optical density at 600 nm (OD_600_) a UV-spectrophotometer (model UV-1600PC, VWR International, Radnor, PA, USA). Liquid samples (1 mL) were collected for determination of the Optical Density at 600 nm (OD_600_) and to monitor cell growth. For 96-well plate assays, 180 µL of medium and 20 µL of inoculum per well were used.

Gas production was evaluated as an indicator of cell growth and active metabolism. Methane (CH_4_), and carbon dioxide (CO_2_) were quantified by gas chromatography (Shimadzu, Kyoto, Japan) to assess microbial metabolic activity. Headspace gas samples (1000 µL) were collected, followed by headspace pressure measurements using a digital manometer.

HFPO-DA (GenX; purity 96.49 %; United States Biological, Texas, USA) was dissolved in water for stock solutions. Final concentrations were 10, 100, and 1000 ng mL^−1^ in the growth and biofilm assays and 100 ng mL^−1^ in the LC–MS/MS, fluoride, EcoPlate, SEM, and RNA-seq experiments. Controls without GenX were run in parallel.

### 2.2 Biofilm formation and scanning electron microscopy

Biofilm formation was measured after 7 days with a commercial biofilm formation assay kit (Dojindo) following the manufacturer’s instructions, in which biofilm grows on the pegs of the plate lid and is stained with crystal violet [16,22]. Absorbance was read at 590 nm. Each GenX treatment had n = 8 replicate pegs, and the control group pooled two plate columns (n = 16). Groups were compared by one-way ANOVA followed by Tukey’s HSD (Honestly Significant Difference) test, and the group letters in Fig. 2 come from that test.

Untreated pegs from the same assay were used for Scanning electron microscopy (SEM). The Texas A&M University Microscopy and Imaging Center Core Facility prepared and imaged the samples. Samples were gently rinsed with water, air-dried, and sputter-coated with 10 nm Pt/Pd (80:20). Imaging was performed on an FEI Quanta Field Emission Gun (FEG) scanning electron microscope with a secondary-electron detector at 5 kV accelerating voltage, spot size 2.5, and a working distance of about 10 mm. Images are shown as acquired, with contrast stretched between the 0.5th and 99.5th percentiles and were not segmented or quantified.

### 2.3 GenX quantification by liquid chromatography–tandem mass spectrometry

Live-cell cultures, autoclaved-cell cultures, and cell-free medium were spiked with 100 ng mL^−1^ GenX and incubated for 7 days (n = 6 per group). At day 7, 1 mL of each live culture was centrifuged. The supernatant was analyzed directly, and the pellet was resuspended in 1 mL phosphate-buffered saline and lysed by heat to give the lysate fraction. Removing magnesium from the buffer or culture media facilitates the lysis of *M. acetivorans* cells [16]. Autoclaved-cell and cell-free controls were processed identically.

GenX was quantified by liquid chromatography–tandem mass spectrometry (LC–MS/MS) on a triple quadrupole mass spectrometer (Altis, Thermo Scientific, Waltham, MA, USA) coupled to a binary-pump High-performance liquid chromatography (HPLC) system (Vanquish, Thermo Scientific). The selected reaction monitoring (SRM) transitions with the highest intensity were identified by direct infusion at 5 µL min^−1^. Samples were kept at 4 °C in the autosampler and 10 µL was injected. Separation used a Hypersil Gold column (5 µm particle size, 50 × 3 mm i.d., Thermo Scientific) at 30 °C with a 9.5 min gradient at 0.6 mL min^−1^. Mobile phase A was water with 0.1 % (v/v) formic acid and B was acetonitrile with 0.1 % (v/v) formic acid: 0–1.0 min, 5 % B; 1.0–6.0 min, linear 5–95 % B; 6.0–8.0 min, 95 % B; 8.0– 8.5 min, 95–5 % B; 8.5–9.5 min, 5 % B for re-equilibration. Detection used negative electrospray ionization (spray voltage 2,500 V, sheath gas 50 and auxiliary gas 10 arbitrary units, ion transfer tube 350 °C, vaporizer 300 °C). The in-source decarboxylation product of the deprotonated molecule ([M–CO_2_–H]^−^, m/z 285.0; [M–H]^−^ = m/z 329) was selected as the precursor ion and fragmented to m/z 169.0 (quantifier, 15 eV) and m/z 119.0 (qualifier, 25 eV), with a dwell time of 50 ms per transition. GenX eluted at 4.8 ± 0.2 min. Data were acquired and processed with TraceFinder 3.3 (Thermo Scientific). Calibration curves (1–5,000 ng mL^−1^) were prepared with matrix-matched standards, and the method quantification limit was 1.5 ng mL^−1^. Quality-control samples were run every 10 samples, with an acceptance criterion of ±15 % of the indicated concentration.

The cell-associated fraction was expressed relative to the mean of the cell-free control (100.7 ng mL^−1^). GenX not recovered in the supernatant or lysate is reported as “not recovered”, not as degradation, because these measurements do not identify its fate. The three groups were compared by one-way ANOVA with Tukey’s HSD (SciPy 1.18.1, Python 3.13) [23].

### 2.4 Fluoride measurement

Free fluoride was measured after 7 days of incubation in live-cell cultures and cell-free controls, both with 100 ng mL^−1^ GenX, using a fluoride ion-selective electrode (ISE; Mettler Toledo, LaF_3_ crystal-membrane electrode) [24]. For each measurement, 500 µL of culture supernatant was mixed with 500 µL of Total Ionic Strength Adjustment Buffer (TISAB) II before analysis. The same TISAB lot and electrode were used for all standards and samples. Standards (0–20 mg L^−1^; 0, 0.025, 0.05, 0.1, 0.25, 0.5, 2.5, 5, 10 and 20 mg L^−1^; three readings each) were prepared in Hepes-HS medium so the standard matrix matched the sample matrix. Between 0.1 and 20 mg L^−1^ the electrode slope was about 58 mV per decade. Below 0.1 mg L^−1^ the response departed from log-linearity (Fig. S1, Table S1), with the 0.05 mg L^−1^ and lower standards reading about 20 mV above the extrapolated line. Sample concentrations were therefore obtained by log-linear interpolation between the two bracketing measured standards and not from a single regression. Six biological replicates were analyzed for each of the live-cell cultures and cell-free controls. Fluoride was converted to molar units with 19.00 g mol^−1^. Net fluoride release was calculated as the live-cell mean minus the cell-free mean and expressed as a percentage of the fluorine initially added, calculated from the nominal GenX concentration and 11 fluorine atoms per HFPO-DA molecule (330.05 g mol^−1^), which gives a theoretical maximum of 3.333 µM. The two groups were compared by Welch’s *t*-test on the molar concentrations (SciPy 1.18.1). Both sample sets fall in the low-concentration segment of the calibration, where the electrode response is least linear, so the percentage is an estimate with that uncertainty.

### 2.5 Biolog EcoPlate profiling

EcoPlates (31 carbon sources in triplicate) were prepared in Hepes-HS medium with methanol, with and without 100 ng mL^−1^ GenX, and incubated at 28 °C in an anaerobic chamber for 7 days. Each well was read at 490 nm and 590 nm. The values reported are OD_490_ at day 7, the same wavelength used for the plate blank. Each plate held three cultures (columns 1–4, 5–8 and 9–12), and the culture was the experimental unit (n = 3 per condition; Welch’s *t*-test). Substrates were grouped into seven metabolic categories [25].

### 2.6 RNA sequencing

*M. acetivorans* cells from cultures exposed to 100 ng mL^−1^ GenX or no GenX for 7 days (6 replicates per group) were suspended in DNA/RNA Shield and sent to Plasmidsaurus, which performed RNA extraction, library preparation, sequencing, and read processing. Reads were assigned to the *M. acetivorans* C2A reference genome (NC_003552). Differential expression was analyzed with DESeq2 [26]. Two GenX samples (GX3 and GX4) were excluded from the differential-expression analysis because of low sequencing depth, leaving n = 4 GenX and n = 6 control samples. Genes with a Benjamini–Hochberg adjusted *p* < 0.05 were considered differentially expressed. The heatmap shows row z-scores of log_2_ (median-of-ratios normalized counts + 1).

### 2.7 Statistics and data presentation

Values are mean ± standard deviation (SD) unless stated otherwise. Box plots show the median and interquartile range with 1.5 × IQR whiskers, and every observation is drawn as a point. Exact *p*-values are given only for significant comparisons. The values behind each figure panel are provided in the Supplementary Excel file.

## 3. RESULTS AND DISCUSSION

### 3.1 Methylotrophic methanogenesis is maintained during GenX exposure

The growth and methylotrophic methanogenesis of *Methanosarcina acetivorans* C2A were not inhibited following exposure to GenX for over 156 hours at concentrations of 10, 100 and 1000 ng mL^−1^ (Fig. 1, Table S4). The cultures followed similar growth trajectories and reached final OD_600_ values of 1.0185 ± 0.0186, 1.0035 ± 0.0476 and 0.9960 ± 0.0147 at 10, 100 and 1000 ng mL^−1^ GenX (n = 4), against 1.0155 ± 0.0272 for untreated cultures, a difference of less than 2 % across treatments.

**Figure 1.**
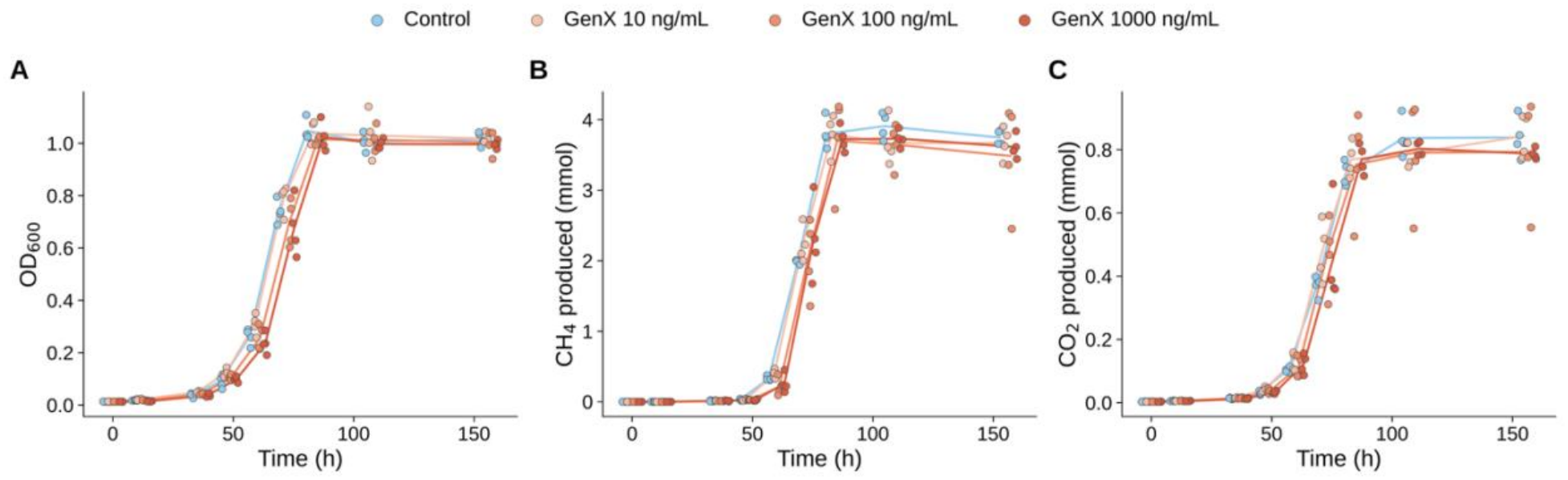
Effect of GenX on the growth and methylotrophic methanogenesis of *Methanosarcina acetivorans* C2A. (A) OD_600_, (B) cumulative CH_4_ and (C) cumulative CO_2_ over 156 h in cultures with no GenX (control) or 10, 100, or 1000 ng mL^−1^ GenX. Points are individual replicate bottles (n = 4 per treatment), and lines connect the mean at each time point.

**Figure 2.**
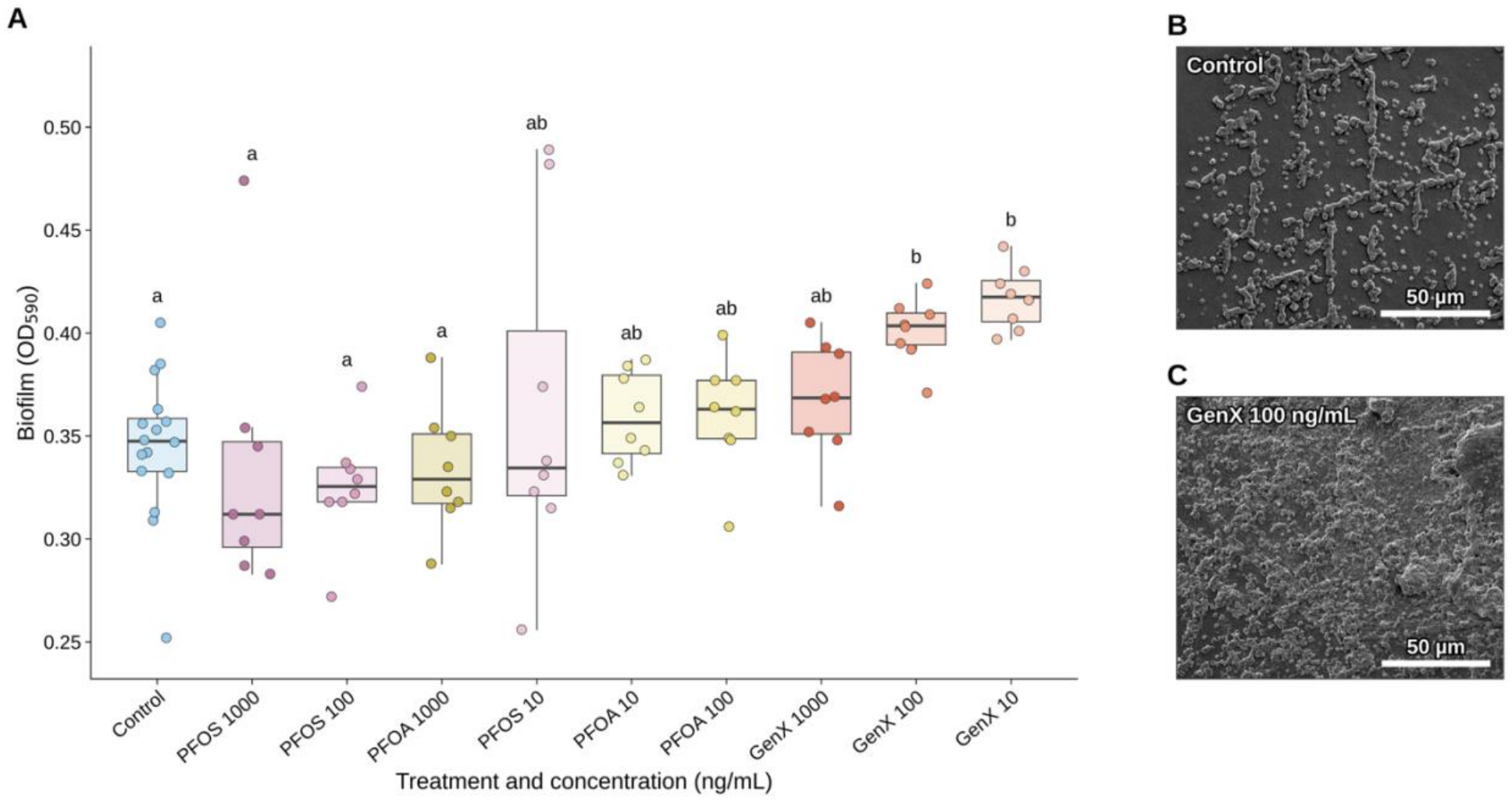
Surface-associated biomass after exposure to PFAS, with SEM examples. (A) Crystal violet staining (OD_590_) of biofilm formed after 7 days on peg lids with GenX, PFOS, or PFOA at 10, 100, or 1000 ng mL^−1^. Boxes show the median and interquartile range (whiskers, 1.5 × IQR), and points are individual pegs (n = 8; control n = 16). Groups sharing a letter do not differ (Tukey’s HSD, α = 0.05, all ten groups compared). (B, C) Representative SEM images (secondary electrons, 5 kV) of peg surfaces from the control and 100 ng mL^−1^ GenX. Scale bars, 50 µm.

Under our cultivation conditions, *M. acetivorans* produces methane (CH_4_) and carbon dioxide (CO_2_) as metabolic products of methylotrophic methanogenesis [21]. The production of these two greenhouse gases followed the same pattern across all GenX concentrations. At 156 h, control cultures produced 3.746 ± 0.103 mmol CH_4_, and cultures exposed to 10, 100 and 1000 ng mL^−1^ GenX 3.670 ± 0.226, 3.485 ± 0.765 and 3.612 ± 0.166 mmol. The values of 100-ng mL^−1^ treatment were more variable, but all treatments fell in a comparable range. CO_2_ production showed no concentration-dependent response either (0.787 ± 0.017 to 0.843 ± 0.069 mmol, against 0.839 ± 0.065 mmol in the control).

These results contrast with previous evidence from mixed communities regarding the effects of PFAS on anaerobic digestion, where perfluorooctanoic acid (PFOA) and perfluorooctane sulfonate (PFOS), at a concentration of 100 ng L^−1^, inhibited acetoclastic methanogenesis [14]. In our experiments, the highest GenX dose (1000 ng mL^−1^) caused no detectable inhibition of growth or methane production in a pure culture of a methylotrophic methanogen. These data suggest that GenX does not affect directly energy conservation during methylotrophic methanogenesis. This finding led us to investigate further how this methanogen tolerates the presence of GenX.

### 3.2. GenX exposure is associated with increased surface-attached biomass

To evaluate whether other types of PFAS have effects on *M. acetivorans*, we exposed cells to PFOS, PFOA, and GenX in 96-well plates, under oxygen-free conditions. Given that a visible increase in biomass was observed in some conditions, we proceeded to evaluate the formation of surface-associated biomass (also known as extracellular matrix or biofilm).

The crystal-violet assay showed differences in surface-associated biomass among the PFAS treatments (Fig. 2A). The untreated control had an OD_590_ of 0.345 ± 0.035. For GenX, the signal was higher at 10 and 100 ng mL^−1^ (0.417 ± 0.015 and 0.401 ± 0.016), and both differed from the control by Tukey’s HSD (adjusted *p* = 0.00269 and 0.04665) (Table S5). The signal at 1000 ng mL^−1^ GenX (0.368 ± 0.029) did not differ from the control (*p* = 0.94483).

This response was not seen to the same extent with the other PFAS tested. PFOS gave 0.364 ± 0.082, 0.326 ± 0.028 and 0.333 ± 0.062 at 10, 100 and 1000 ng mL^−1^, and PFOA 0.359 ± 0.022, 0.360 ± 0.028 and 0.334 ± 0.030. None differed from the no-PFAS control condition. The higher signal was therefore most evident at the two lower GenX concentrations and was not a general response to PFAS exposure. The absence of an increase at 1000 ng mL^−1^ suggests that the response is not proportional to the dose. This also suggests that the effect of this high concentration of PFAS could be different or influenced by its solubility in liquid media with a high concentration of salts.

Crystal violet stains material retained on the surface and does not distinguish cells from extracellular matrix. The increase in OD_590_ is therefore an increase in surface-associated biomass, and not a direct measurement of extracellular polymeric substances or biofilm architecture. SEM micrographs of the peg surfaces after 7 days gave qualitative context (Fig. 2B,C, Fig. S2). In the representative fields shown, the control surface carried scattered cells and short chains on a smooth background, whereas the GenX surface was covered by a denser granular layer. These are individual fields that were not quantified; therefore, they illustrate the result obtained with crystal violet but do not constitute an independent measurement of coverage.

Our results indicate that GenX exposure is associated with modification on the surface attachments and extracellular matrix formation in *M. acetivorans*. The biofilm-like phenotype may represent a protective response that limits cellular exposure to GenX, a modification of cell-surface interactions, or an indirect consequence of changes in its physiology. However, the underlying mechanism remains unclear. Surface attachment and extracellular matrix formation are established responses of *M. acetivorans* to environmental perturbations. This methanogen produces an extracellular matrix and biofilm in response to oxidative stress induced by cadmium and oxygen [15,16] and synthesizes extracellular polymeric substances during growth on biochar [17].

### 3.3 GenX is recovered from cell-associated fractions, while extracellular fluoride increases during exposure

To follow the fate of GenX, the compound was quantified in culture supernatants and cell-associated fractions after 7 days at a nominal 100 ng mL^−1^ (Fig. 3). Cell-free controls contained 100.7 ± 7.28 ng mL^−1^, taken as 100 % recovery (Table S3). Autoclaved-cell cultures contained 90.35 ± 5.98 ng mL^−1^ (89.7 %). Lysates from live-cell cultures contained 44.5 ± 3.58 ng mL^−1^, or 44.2 % of the cell-free concentration (Fig. 3B,C, Table S3). GenX in the supernatant of live-cell cultures was below the method quantification limit of 1.5 ng mL^−1^.

**Figure 3.**
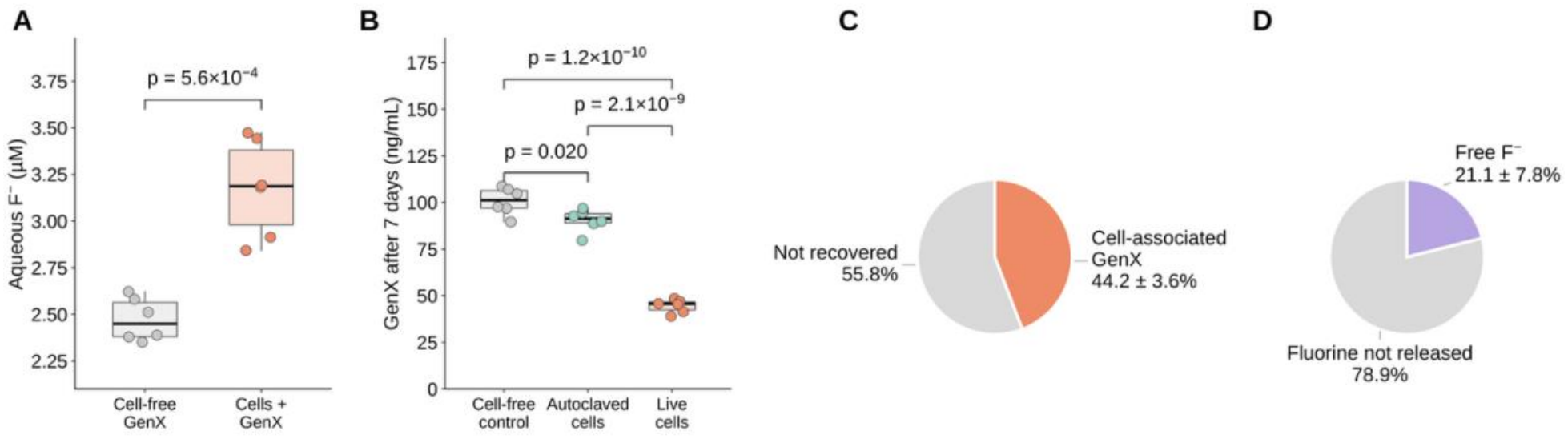
GenX recovery and fluoride release after 7 days. (A) Free fluoride in the medium of cell-free controls and live-cell cultures with 100 ng mL^−1^ GenX, measured by ion-selective electrode (n = 6; Welch’s *t*-test). (B) GenX measured by LC–MS/MS in cell-free controls, autoclaved-cell cultures, and live-cell lysates (n = 6; Tukey’s HSD); GenX in live-cell supernatants was below the quantification limit (1.5 ng mL^−1^). (C) Cell-associated GenX (live-cell lysate) as a percentage of the cell-free control; the rest was not recovered. (D) Net free fluoride as a percentage of the fluorine in the added GenX (11 F per molecule, 3.333 µM); the rest was not released as free fluoride. Boxes show the median and interquartile range, and points are individual replicates.

Lysate recovery from live cells was significantly lower than from both the cell-free control and the autoclaved-cell treatment (Tukey’s HSD, *p* = 1.2 × 10^−10^ and 2.1 × 10^−9^). The cell-free and autoclaved treatments also differed, by a smaller margin (*p* = 0.020). Biomass alone was therefore associated with a modest reduction in measured GenX, whereas incubation with live cells gave a much lower recovery of the parent compound.

These findings are consistent with previous studies in which GenX biotransformation was not observed [11] and removal was attributed primarily to adsorption by wastewater microbial consortia [12]. Nevertheless, the inability of heat-killed cells to reproduce the response of live *M. acetivorans* indicates that passive removal alone is unlikely to explain the observed changes in GenX recovery. Because the analytical method quantified only parent GenX, the fate of the unrecovered fraction cannot be determined, and further experiments are needed to confirm intracellular accumulation of GenX. This fraction may include GenX that remained strongly associated with biomass as well as transformation products not captured by the analysis. Consequently, while our results show that live cells of *M. acetivorans* substantially alters the recovery and partitioning of GenX, they do not permit conclusions regarding the extent of GenX transformation or mineralization.

Free fluoride provided complementary evidence (Fig. 3A,D) of potential biotransformation of GenX by *M. acetivorans*. Cell-free controls contained 2.472 ± 0.115 µM, and cultures exposed to GenX contained 3.174 ± 0.261 µM after 7 days (Table S2). The net increase of 0.702 µM was significant (Welch’s *t*-test, *p* = 5.6 × 10^−4^). Relative to the 3.333 µM expected from complete release of the 11 fluorine atoms of 100 ng mL^−1^ GenX, it represents about 21.1 ± 7.8 % of the added fluorine (Fig. 3D).

These estimates should be interpreted with caution. The measured fluoride concentrations fell within the 0.05-0.1 mg L^−1^ region of the electrode calibration curve (Fig. S1), where electrode response deviated from log-linearity, requiring interpolation between standards. Furthermore, fluoride associated with biomass was not measured, meaning that the reported values represent extracellular fluoride rather than a complete fluorine mass balance [24]. Although elevated fluoride concentrations in GenX-exposed cultures coincided with reduced recovery of parent GenX in live-cell treatments, these observations do not provide direct evidence of GenX defluorination. Instead, they are consistent with, but do not prove, the occurrence of fluorine-removing reactions in *M. acetivorans*. Because the anaerobic bacterium *Dehalococcoides* can cleave C-F bonds in some polyfluorinated compounds [9], and because such transformations are strongly influenced by molecular structure [10], the fate of the unrecovered fluorine remains an important topic for future mechanistic investigations. Measuring biomass-associated fluoride and evaluating fluoride-detoxification systems [18] will help clarify whether fluoride production contributes to the physiological response of *M. acetivorans* to GenX.

### 3.4. GenX exposure induces transcriptional changes in methanogenesis, nitrogen metabolism and metal-associated functions

Although growth and methane production were maintained, RNA-seq revealed a set of transcriptional changes after 7 days at 100 ng mL^−1^ GenX (Fig. 4). Differential expression analysis identified 21 genes with adjusted *p* < 0.05, 14 with higher and seven with lower transcript abundance in the GenX treatment (Fig. 4B,C, Table S7). Two GenX libraries were excluded because of insufficient sequencing depth, leaving four GenX and six control samples (Fig. 4A).

**Figure 4.**
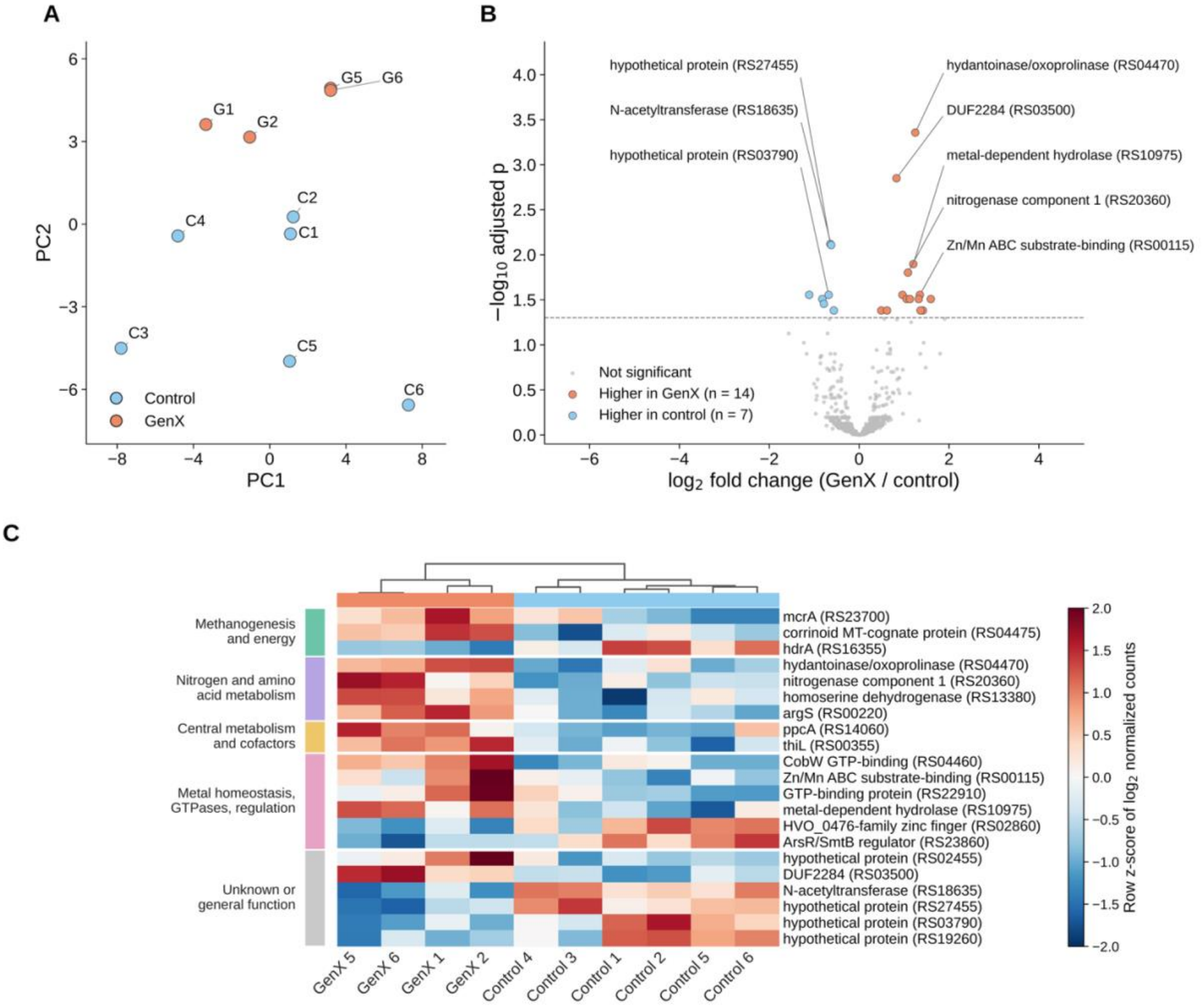
Transcriptional response of *M. acetivorans* to 100 ng mL ^−1^ GenX after 7 days. (A) Principal component analysis of samples (GenX n = 4, control n = 6). (B) Volcano plot of DESeq2 results (2,717 genes tested); genes with adjusted *p* < 0.05 are colored as higher in GenX or higher in control. (C) Heatmap of the 21 differentially expressed genes, shown as row z-scores of log_2_ (median-of-ratios normalized counts + 1) and grouped by functional category.

Among genes of methylotrophic methanogenesis and energy conservation [27], *mcrA* (MA_RS23700), encoding the alpha subunit of methyl-coenzyme M reductase, had higher transcript abundance (log_2_FC = 1.129; adjusted *p* = 0.0310). A corrinoid methyltransferase-cognate protein gene, MA_RS04475, was also higher (log_2_FC = 0.965; adjusted *p* = 0.0279), whereas *hdrA* (MA_RS16355), associated with heterodisulfide reduction and electron-bifurcation, was lower (log_2_FC = −1.112; adjusted *p* = 0.0279). The contrasting responses indicate selective changes in methanogenesis-associated functions and not a uniform suppression of the pathway. These findings are consistent with the maintenance of methylotrophic methanogenesis, as indicated by the unchanged 3:1 molar ratio of methane to carbon dioxide production [28], although transcript abundance alone cannot establish changes in enzyme activity or pathway flux. These transcriptional changes are consistent with previous studies reporting alterations in methanogenesis pathways in response to energy and redox stress [29,30]; however, the mechanisms by which GenX exposure induces these broader transcriptional responses remain unclear.

Several differentially expressed genes are related to nitrogen and amino acid metabolism [31]: MA_RS04470, annotated as a hydantoinase/oxoprolinase (log_2_FC = 1.249; adjusted *p* = 0.00044), MA_RS20360, nitrogenase component 1 (log_2_FC = 1.086; adjusted *p* = 0.0158), MA_RS13380, homoserine dehydrogenase (log_2_FC = 1.058; adjusted *p* = 0.0310), and *argS* (log_2_FC = 0.492; adjusted *p* = 0.0415).

Another group of genes are related to metal homeostasis and regulation. A Zn/Mn ABC transporter substrate-binding protein gene (MA_RS00115; log_2_FC = 1.352; adjusted *p* = 0.0279), a metal-dependent hydrolase gene (MA_RS10975; log_2_FC = 1.205; adjusted *p* = 0.0127) and a CobW GTP-binding protein gene (MA_RS04460; log_2_FC = 1.594; adjusted *p* = 0.0310) were higher. The ArsR/SmtB-family regulator MA_RS23860 (log_2_FC = −0.819; adjusted *p* = 0.0310) and a zinc-finger protein gene (MA_RS02860; log_2_FC = −0.563; adjusted *p* = 0.0415) were lower. The data do not establish whether these changes reflect direct interaction with GenX, secondary physiological effects, or broader reallocation of cellular resources, but these findings suggest that metal homeostasis could be related to GenX exposure.

The remaining genes included hypothetical proteins and genes of central metabolism and cofactor biosynthesis, for example *thiL* (log_2_FC = 0.621; adjusted *p* = 0.0415) and *ppcA* (log_2_FC = 1.366; adjusted *p* = 0.0415). This transcriptional response encompassed multiple functional categories, suggesting broader metabolic adjustments that may support the synthesis of intermediates required for biomass production from methanol [31] and contribute to biofilm formation and extracellular matrix synthesis.

Overall, these transcriptional changes, along with sustained gas production, suggest that GenX partially affects nutrient metabolism, but *M. acetivoras* is able to response and mitigate this effect.

### 3.5. GenX exposure is associated with higher EcoPlate substrate-associated signals

The Biolog EcoPlate assay compared color development in cultures incubated with and without 100 ng mL^−1^ GenX for 7 days (Fig. 5, Table S8), using the tetrazolium-based community-level profiling format [25]. The mean OD_490_ across the 31 carbon-source wells was higher with GenX. At the culture level, the mean was 1.193 ± 0.035 for GenX-exposed cultures and 0.943 ± 0.046 for controls, an increase of about 26.5 % (Welch’s *t*-test, *p* = 0.00225; three cultures per condition).

**Figure 5.**
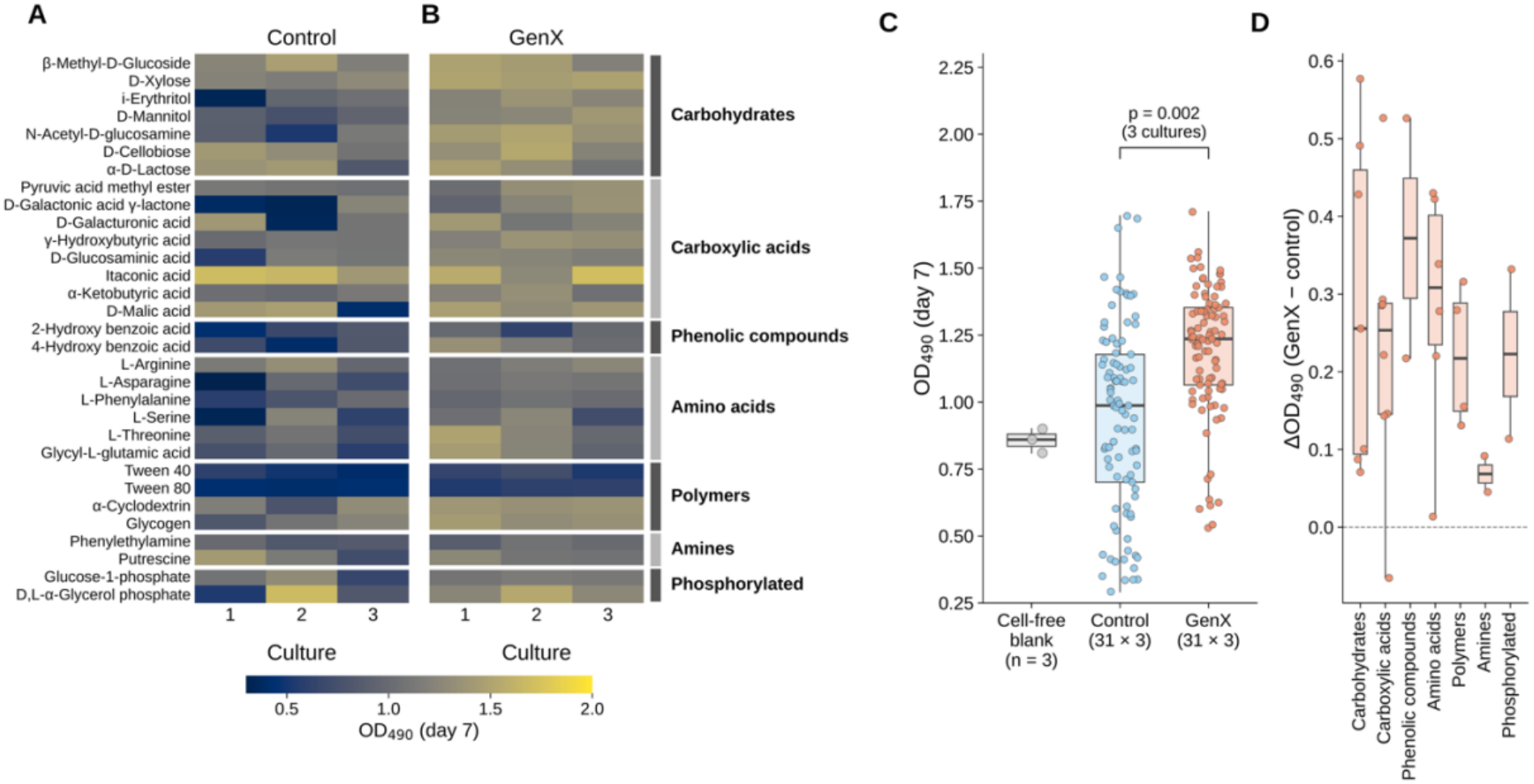
Biolog EcoPlate profile with and without GenX. (A, B) OD_490_ for each of the 31 carbon sources after 7 days in control (A) and 100 ng mL^−1^ GenX (B) cultures, grouped by substrate category (three cultures per condition; rows share the same color scale). (C) Individual substrate-by-culture OD_490_ values, with the cell-free blank and the culture-level comparison (Welch’s *t*-test, n = 3 cultures). (D) Difference in OD_490_ (GenX − control) for each substrate, by category.

At the substrate level, 30 of the 31 substrates had higher OD_490_ under GenX (Fig. 5A,B). The largest differences were for N-acetyl-D-glucosamine (0.850 to 1.427; ΔOD_490_ = 0.577), D-galactonic acid γ-lactone (0.649 to 1.176; 0.527), 4-hydroxybenzoic acid (0.644 to 1.170; 0.526), i-erythritol (0.781 to 1.272; 0.491), glycyl-L-glutamic acid (0.773 to 1.203; 0.430) and L-asparagine (0.663 to 1.086; 0.422). Itaconic acid was the only substrate with a lower mean (1.581 to 1.515; ΔOD_490_ = −0.065). The increases appeared in carbohydrates, carboxylic acids, amino acids, phenolic compounds, and polymers (Fig. 5D).

These measurements represent substrate-associated OD_490_ signals rather than direct estimates of substrate consumption or carbon flux. Nevertheless, the observed responses suggest that GenX exposure may alter carbon utilization patterns, potentially as part of a broader stress response. Enhanced co-utilization of substrates for the production of biosynthetic intermediates has previously been linked to the redox stress response in *M. acetivorans* [31,32]. Because the assay measures color development, the increased signal could reflect enhanced substrate utilization, changes in cellular redox activity, or other physiological processes, and additional analyses will be required to distinguish among these possibilities. When considered alongside the transcriptomic data, these results indicate that *M. acetivorans* maintains methanogenesis during GenX exposure while undergoing broader physiological adjustments beyond methane production.

## 4. Conclusions and further directions

Here, we show that *M. acetivorans* tolerates environmentally relevant concentrations of GenX (up to 1000 ng mL^−1^) and responds through substantial physiological remodeling, including extracellular matrix formation and transcriptional responses. The increased association of GenX with live-cell biomass suggests that surface-associated processes may reduce GenX bioavailability and contribute to cellular tolerance.

Overall, our results identify *Methanosarcina acetivorans* as a potential model for investigating the effect of PFAS in anaerobic archaea. Our results provide insights that advances our understanding of the interactions between PFAS and microorganisms, as well as the potential roles of methanogens in the environmental fate of emerging fluorinated contaminants. More broadly, these findings highlight the importance of understanding how emerging contaminants interact with microbial one-carbon metabolism, a process central to anaerobic carbon cycling and methane production in natural and engineered ecosystems, such as bioreactors and wastewater treatment systems.

Future studies incorporating time-resolved chemical analyses, transformation-product identification, complete fluorine mass balances, and functional validation of candidate genes will be necessary to elucidate the mechanisms underlying these responses. In particular, quantification of biomass-associated fluoride, characterization of extracellular matrix components, and genetic analyses of fluoride-handling and stress-response pathways will help determine whether *M. acetivorans* actively participates in PFAS transformation or primarily mitigates exposure through extracellular sequestration.

## Acknowledgments

This work was supported by the National Institute of Standards and Technology (NIST) project entitled “Bioenvironmental Security and Training Program” (Award number 60NANB24D118), the U.S. National Science Foundation (NSF) Emerging Frontiers in Research and Innovation project entitled “High-throughput synthetic biology approaches for mixed plastic degradation and reutilization” (Award number EFMA-2132156), and start-up funds granted to MGS-M by the University of Connecticut (UConn). We thank the founders, organizers, and members of the Archaea Power Hour and Archaea.Bio initiatives for building a vibrant global community that promotes archaeal research, fosters collaboration, and facilitates the open exchange of protocols, tools, and scientific ideas.

## Authorship contributions

**Esau De la Vega-Camarillo:** Conceptualization, Methodology, Investigation, Formal analysis, Data curation, Visualization, Project administration, Writing – original draft, Writing – review & editing.

**Cesar Ovando-Ovando:** Methodology, Investigation, Formal analysis, Data curation, Writing – review & editing.

**Saurav Kumar Mathur:** Methodology, Writing – review & editing.

**Jorge Arreola-Vargas:** Conceptualization, supervision, Writing – review & editing.

**Sanjay Antony-Babu:** Resources, Supervision, Funding acquisition, Writing – review & editing.

**Won Bo Shim:** Resources, Supervision, Project administration, Funding acquisition, Writing – review & editing.

**Michel Geovanni Santiago-Martínez:** Conceptualization, Methodology, Investigation, Supervision, Project administration, Resources, Writing – original draft, Writing – review & editing.

## Data and materials availability

All data are available in the main text and the supplementary materials. Files with raw data will be deposited in a publicly accessible GitHub repository once this manuscript has been published following a peer-review process.

## Declaration of generative AI and AI-assisted tools

Claude (Anthropic) was used to assist with coding and data querying. All AI-assisted code, analyses, and outputs were reviewed and validated by the authors, who take full responsibility for the accuracy and integrity of the manuscript.

